# Genomic insights into population structure and migratory connectivity in a Palearctic passerine, Blyth’s reed warbler (*Acrocephalus dumetorum*)

**DOI:** 10.64898/2026.12.05.771630

**Authors:** Farah Ishtiaq, Namrta Daroch, Bengt Hansson, Radka Reifova, Pavel Munclinger, Sabuj Bhattacharyya, Staffan Bensch

## Abstract

The Blyth’s reed warbler (BRW; *Acrocephalus dumetorum*) is a long-distance Palearctic migrant whose global population almost entirely winters in the Indian subcontinent. In migrating species, understanding population structure, genetic variation, and migratory connectivity between breeding and non-breeding areas is vital to predict population dynamics under global change. We used a genotyping-by-sequencing (GBS) approach to identify single nucleotide polymorphisms (SNPs) to explore the genetic structure and migratory connectivity between two breeding populations (Finland and Kazakhstan) and samples from stopover and wintering sites (India) of the BRW. A total of 308 unlinked, putatively neutral, genome-wide SNPs were identified. Our study found low, but significant, levels of genetic differentiation among the sampled BRW populations and a clear population structure. We show that the majority of BRW individuals sampled from North and South India display genetic profiles that are different from populations in Finland and Kazakhstan. This pattern suggests that some individuals from the Finland/Kazakhstan populations overwinter at these sites, whereas most of the birds may originate from unsampled breeding populations of this widely distributed species. The novel SNP markers provide a first insight into the population ecology and inform the conservation needs of an understudied species using the Indo-European flyway. Specifically, our data align with previous predictions that birds from across a broad breeding range converge in a substantially smaller wintering region. Thus, adverse changes at wintering sites may have a disproportionate impact on the whole species.

## 1. Introduction

Migration is an annual movement that shapes a fundamental component of a species’ life-history and ecological niche (Dingle and Drake 2007). From an evolutionary perspective, migration evolved to exploit seasonal habitats and to enhance overall survival and fitness. The selection of migration routes and the distance between breeding and wintering areas are some of the factors that have survival and fitness consequences for a species. From a conservation perspective, it is important to understand the strength of migratory connectivity between breeding and wintering sites (Webster *et al*. 2002, Finch *et al*. 2017). This can range from strong connectivity, where individuals from the same breeding sites migrate to the same wintering sites, to weak connectivity, where individuals spread out across a range of wintering areas, leading to more inter-mixing of populations. Identifying where populations winter can reveal the location-specific factors − habitat loss, predation, exposure to diseases, and climate change − that drive trends in long-distance migrants (Webster *et al*. 2002). For migratory birds, this degree of connectivity is particularly important, where persistence and protection of suitable wintering habitat can be as important as conserving the breeding grounds. Knowing the degree of genetic connectivity for breeding and wintering populations can also help predict the impact of environmental stressors in a particular area or delineate parasite transmission routes (Altizer *et al*. 2011). Therefore, understanding genetic connectivity between populations is fundamental to both conservation and disease ecology perspectives.

Migratory connectivity in bird populations and preference for wintering sites has been documented in a variety of species using stable isotopes, geolocators (Stutchbury *et al*. 2009), GPS tags, and low-resolution genetic markers (e.g., microsatellites). However, most of these techniques are labour intensive, either relying on large sample sizes (microsatellites and isotopes) or recapture of birds at deployment sites (geolocators and GPS tags) to download archived data. Most European migratory birds spend the non-breeding period south of their breeding sites, some reaching southern Africa (Briedis *et al*., 2020), while a few migrate southeast along the Indo-European flyway to wintering areas in the Indian subcontinent (e.g., Red-spotted Bluethroats; Lislevand *et al*. 2015; Common Rosefinches; Stach *et al*. 2017; Lisovski *et al*. 2021, Paddyfield Warbler; Brlík *et al*. 2018; Red-breasted Flycatchers, Booted Warblers; Chernetsov and Markovets 2022). There is evidence that different breeding populations of European migrant birds follow different wintering grounds, which are shaped not only by geographic features, but also by biotic and abiotic factors such as suitable habitats with available food resources (Koleček *et al*. 2016; Procházka *et al*. 2018). For example, Great Reed Warblers (*Acrocephalus arundinaceus*) from a single European breeding population spread across most of West Africa in the non-breeding season (Lemke *et al*. 2013), whereas Common Nightingales (*Luscinia megarhynchos*) from spatially separate European breeding populations remain reasonably separated on their West African non-breeding grounds (Hahn *et al*. 2013). Using geolocator data, there is limited information on the migration ecology, routes and schedules, and precise non-breeding sites of species and populations using the Indo-European flyway (e.g., Common Rosefinch, *Carpodacus erythrinus*; Stach *et al*. 2016; Paddyfield Warbler, *Acrocephalus agricola*; Brlík *et al*. 2018). More recently, genome-wide single nucleotide polymorphisms (SNPs) have helped define the genetic connectivity or the lack of population structure across geographical areas (e.g., Kraus *et al*. 2013, Zhao *et al*. 2020, Jenkins *et al*. 2019, Yan *et al*. 2021).

The Blyth’s Reed Warbler (*Acrocephalus dumetorum*) (hereafter BRW) is a habitat specialist, long-distance Palaearctic passerine with a wide geographical distribution during breeding that concentrates to a much smaller wintering area. The breeding range covers Eastern Europe, East to Central Russia, South to North Afghanistan, whereas almost the entire non-breeding range is in the Indian subcontinent and Myanmar (Dyrcz 2020). In northern India, the BRW occurs as a passage migrant from April–May and October–November, whilst most of the population winters in southern India (Ali & Ripley 1973, Gaston 1976, SoIB 2020). However, nothing is known about how the various breeding populations are distributed in the non-breeding areas. We lack information on genetic connectivity and population structure between breeding and wintering populations.

In this study, we used the genotyping by sequencing (GBS) technique, to develop high resolution genome-wide SNP markers to understand the genetic differentiation and population structure in BRW. For a monotypic songbird converging to a smaller wintering area, we expect: (i) to find low levels of structure between breeding populations and wintering sites due to rapid range expansion and a small wintering compared to breeding range; (ii) to find weak spatial convergence (low migratory connectivity) and genetic clustering, pattern that seems to be frequent in long-distance migrants of the same genus, *Acrocephalus* wintering in South Asia (Paddyfield Warbler; Brlík *et al*. 2018) and West Africa (Great Reed Warbler; Lemke *et al*. 2013).

## 2. Methods

### 2.1 Tissue sample collection

Blood samples from the breeding populations of the BRW were collected from two locations: Finland in 2010 (Reifová *et al*. 2016) and Sorbulak Lake, Kazakhstan in 2018. The BRW were sampled in North and South India at four locations. In North India, the BRW occurs as a passage migrant from April–May and October–November, with two waves of arrival. In North India, bird sampling was conducted in Uttarakhand in the low to mid elevation Himalayas in Dehradun (640 m above sea level (a.s.l.)), Mandal (1800 m a.s.l.) and Anusuya (2000 m a.s.l.) in 2014–2016. In South India, the BRW is the most common winter migrant, where sampling was conducted in Bangalore, Karnataka (900 m a.s.l.) from October–March in 2014–2015 (Fig. 1, Table 1).

**Figure 1.**
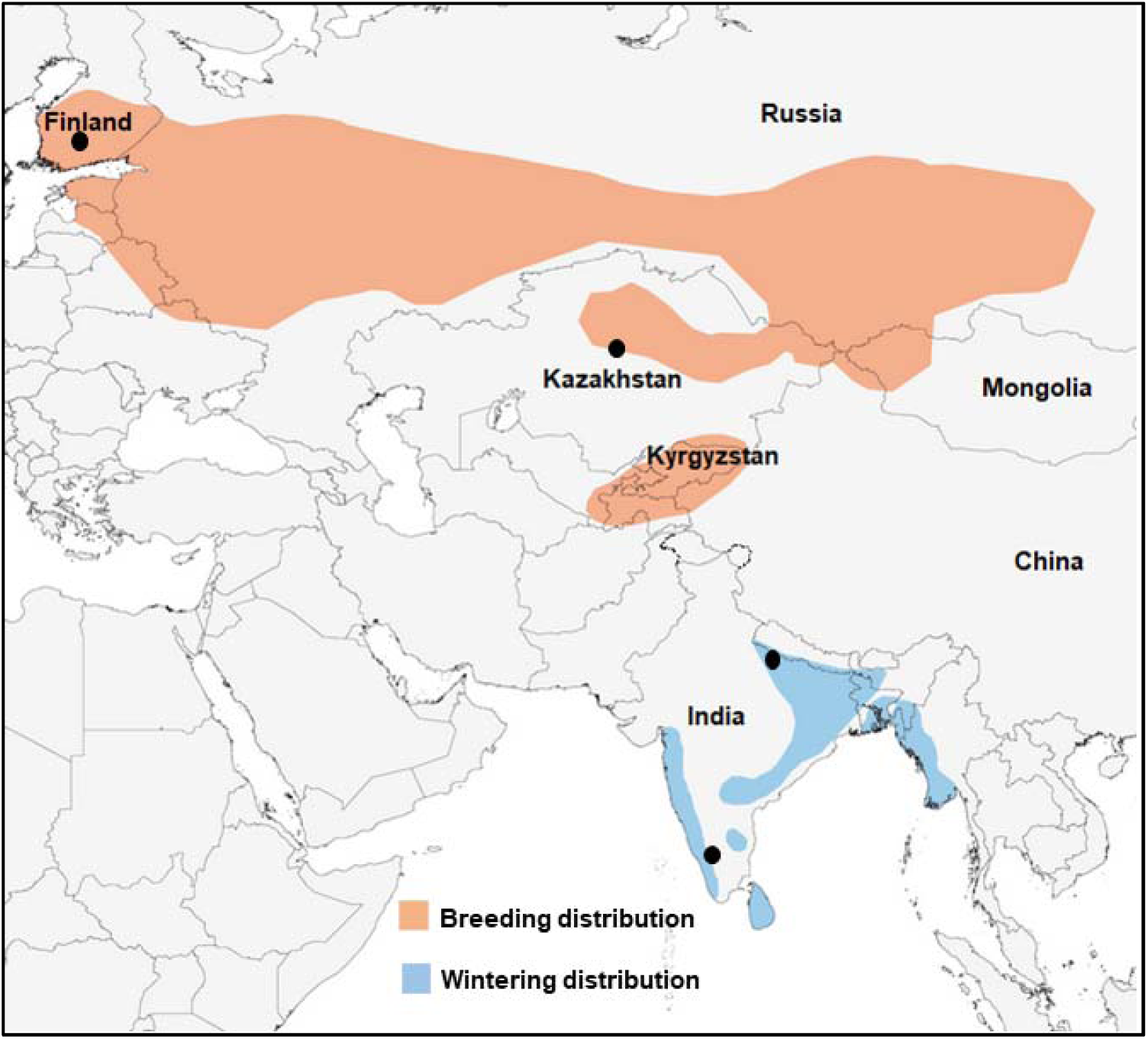
Breeding and wintering distribution of Blyth’s reed warbler. Black dots represent sampling locations. Map modified from Birds of the World (Lynx Edicions/BirdLife International).

**Table 1.** Sample sizes (*N*), latitude and longitude coordinates for each sampling location where blood samples were collected for genomic analyses. AR: allelic richness, PA: private alleles, Ho: observed heterozygosity, He: expected heterozygosity, *F*_Is_: inbreeding coefficient.

| Location | Latitude | Longitude | AR | PA | Ho | He | *F*<sub>IS</sub> |
|---|---|---|---|---|---|---|---|
| *Breeding locations* |  |  |  |  |  |  |  |
| Finland (15) | 60°18'N | 24°31'E | 1.67 | 2 | 0.26 | 0.18 | –0.24 |
| Kazakhstan (18) | 43°39'N | 76°51'E | 1.70 | 2 | 0.26 | 0.19 | –0.21 |
| *Passage migrant and wintering individuals* |  |  |  |  |  |  |  |
| **North India stopover sites** |  |  |  |  |  |  |  |
| Anusuya (4) | 30°47'N | 79°28'E | 1.35 | 4 | 0.27 | 0.18 | –0.39 |
| Mandal (3) | 30°44'N | 79°27'E | 1.37 | 0 | 0.31 | 0.19 | –0.54 |
| Dehradun (17) | 30°17'N | 77°58'E | 1.36 | 8 | 0.29 | 0.20 | –0.29 |
| All populations North India (24) |  |  | 1.65 | 12 | 0.29 | 0.19 | –0.27 |
| **South India wintering location** |  |  |  |  |  |  |  |
| Bangalore (39) | 13°32'N | 77°38'E | 1.67 | 35 | 0.26 | 0.18 | –0.19 |

We used mist nets to trap the birds. Each captured individual was identified, ringed, weighed, and a moult score was recorded following Ginn and Melville (1983) before being released at the site after processing. From each bird, 20–40 μL of blood was sampled from the sub-brachial wing vein. Blood samples were stored in 500 μL SET Buffer (0.15 M NaCl, 0.05 M Tris, 0.001 M EDTA, pH 8.0) in the field and subsequently transferred to −20 °C in the lab. Blood samples were stored in ethanol in Finland and on FTA cards in Kazakhstan.

### 2.2. Population genetic analysis

Genomic DNA was extracted using DNeasy Blood and Tissue kit (Qiagen Inc., Valencia, CA, USA) and quantified using nanodrop. Reduced-representation libraries for Illumina sequencing were constructed using genotype-by-sequencing (GBS) method following Elshire *et al*. (2011). Specifically, DNA fragments were digested using restriction enzyme *Ape*KI (New England Biolabs, Ipswich, MA) (full details in Supp. Mat. S1).

After cleaning and demultiplexing of raw data, we aligned reads using BWA-MEM version 0.7.17 (Li and Durbin 2009) to the reference genome of a phylogenetically closest sister species, the great reed warbler (*Acrocephalus arundinaceus*) (GenBank assembly accession: GCA_013398685.1), showing divergence within the *Acrocephalus* clade around 10 million years (Jetz *et al*. 2012). Sequencing depth per sample was 2.3× (range 0.2–6.1×; Suppl. Table S1). Variant calling was done using the HaplotypeCaller module of GATK v4.1.7 (McKenna *et al*. 2010) in GCVF mode. Genotypes of all 97 samples were called jointly, using GATK GenotypeGVCFs. SNPs were preliminarily filtered using the GATK VariantFiltration function by following the GATK Best Practices recommendations (Van der Auwera *et al*. 2013). Stringent SNP filtering was conducted to discard false positive SNPs as recommended by GATK developers (see Fig. S1).

The outputted VCF file was filtered with vcftools version 0.1.13 (Danecek *et al*., 2011) to remove indels and only include biallelic SNPs where minimum genotype quality score <40, minimum depth ≥ 8×, minimum minor allele frequency > 0.01, and where SNPs were called in at least 70% of individuals. A minimum read depth of coverage of ≥5× is considered desirable for genotyping-by-sequencing (Kenny *et al*., 2011; Peterson *et al*., 2012). In total, we identified 9,726 single nucleotide polymorphisms (SNPs) across the genome. Using this quality filtered set, we completed a second round of filtering where we discarded low-quality SNPs and low coverage individuals for a final set of variants with <20% missing genotypes per SNP. This final set of 308 SNPs and 97 individuals was used to assess population structure and develop a downstream SNP panel for population assignment.

Summary statistics (number of individuals genotyped, number of private alleles, allelic richness, observed heterozygosity (H_obs_), expected heterozygosity (H_exp_), and Wright’s *F* statistics (*F*_IS_) were calculated for GBS data using the *poppr* (Kamvar *et al*. 2014) package. To understand the population genetic structure of BRW, we used two approaches: (i) principal component analysis (PCA) and (ii) discriminant analysis of principal components (DAPC) (Jombart and Ahmed 2011) by executing the *adegenet* package. In DAPC, data are first transformed using a principal component analysis (PCA) and subsequently, genetic clusters were identified using discriminant analysis. In addition to using PCA to visualize data clustering a priori, we used the *find*.*clusters* function to detect the number of genetic clusters in our dataset without prior population information, retaining all PCs and selecting the number of clusters based on the lowest Bayesian Information Criterion (BIC; Jombart 2008) value. It uses the *K*-means clustering, which decomposes the total variance of a variable into between-group and within-group components. A cross-validation function (*Xval*.*dapc*) was used to confirm the correct number of PCs to be retained. These group memberships were then used to assess the spread of clusters in PC space using the *dapc* function.

Finally, to quantify the geographic and genetic differentiations, we estimated genome-wide average pairwise *F*_ST_ (Weir and Cockerham, 1984) in the *dartR* package (Gruber *et al*. 2018) using the *gl.fst.pop* function. This function computes locus-wise *F*_ST_ and averages across loci and performs a bootstrap resampling of loci to generate confidence intervals (CI) and p-values testing whether pairwise *F*_ST_ differs from zero. All statistical analyses were performed in R v3.3.1 (R Development Core Team 2016).

## 3. Results

### 3.1 Intra population diversity

Illumina HiSeq generated close to a million reads per sample. After parsing barcodes and removing sequences containing pieces of Illumina adaptors, 467,577,348 reads for 97 individuals were retained for subsequent analyses (see Suppl. Table 1). The average number of individuals sampled at a locus ranged from 12 (Finland) to 31 (Bangalore, South India). Inbreeding coefficient *F*_IS_ values were negative for all populations, indicating an excess of heterozygosity and absence of inbreeding (Table 1). The average *F*_IS_ (inbreeding coefficient) ranges from − 0.19 to − 0.54. The *F*_IS_ estimate within the sampled locations were lowest in Finland (*F*_IS _= − 0.24) followed by Kazakhstan (*F*_IS_ = − 0.21), whereas the highest *F*_IS_ estimate was observed in Bangalore, South India (*F*_IS_ = − 0.19).

### 3.2 Population structure

Genome-wide *F*_ST_ estimates for BRW exhibited low genetic differentiation (mean *F*_ST_ =0.005, range: 0.002–0.014) and estimates for most contrasts were not significantly different from zero. Pairwise *F*_ST_ estimates between the breeding populations, Kazakhstan and Finland (*F*_ST_ =0.002; 95% CI: 0.005 to 0.032; *P*<0.0001), were weak, followed by the individuals sampled in stopover sites and wintering location, South India and North India (*F*_ST_ =0.040; 95% CI: −0.012 to −0.116; *P*=0.21). Similar estimates were observed between Finland and North India (*F*_ST_ =0.007; 95% CI: −0.029 to 0.057), Finland and South India (*F*_ST_=0.035; 95% CI:0.014 to 0.064; *P*<0.0001), Kazakhstan and North India (*F*_ST_ =0.037; 95% CI: −0.016 to 0.11; *P*=0.21) and Kazakhstan and South India (*F*_ST_ =0.007; 95% CI: −0.003 to 0.21; *P*=0.16).

The PCA-based method of population clustering showed four genetic clusters. The first two principal components accounted for 10.3% of the genotypic variation and revealed differentiation between groups; individuals sampled in breeding locations were genetically different from individuals sampled in stopover locations in North India (Fig. 2A). There was significant structure between Finland and Kazakhstan breeding populations. The first three components of PCA, which explained 42.2%, 36.8% and 21% of the variance, respectively, were retained for the discriminant analysis with the DAPC function (Fig. 2B) and found evidence of population structure associated with breeding populations and winter locations as Finland and Kazakhstan were differentiated.

**Figure 2.**
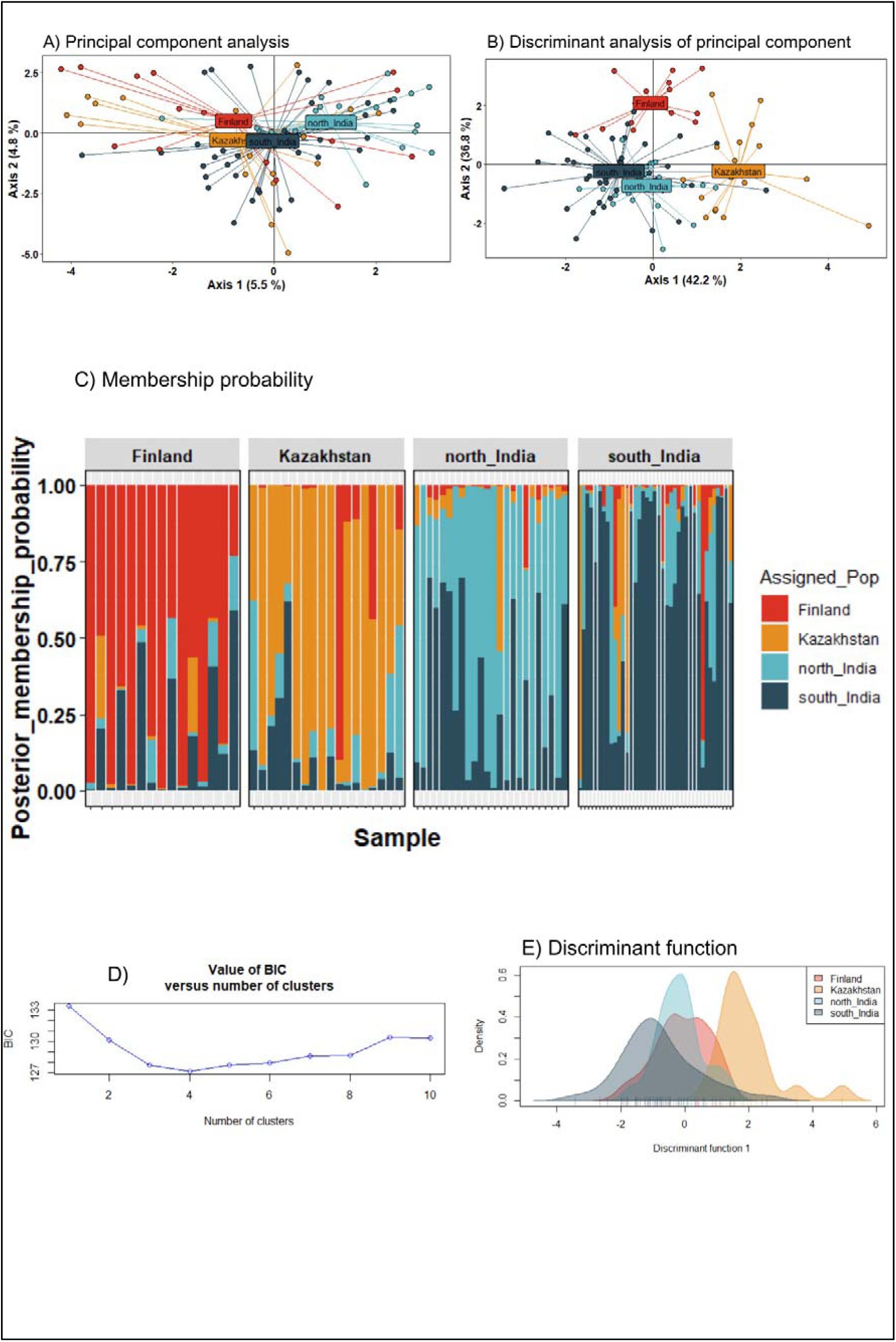
A: Genetic variation among individual Blyth’s reed warblers, as illustrated by the first two principal components from a Principal Component Analysis (PCA) on the genotype covariance matrix; B: Genetic clustering of four BRW locations using the Discriminant Analysis of Principal Component (DAPC); C: The posterior probability of each sample’s assignment to a particular cluster mapped; D: The BIC value for each possible value of K, where lower values indicate more optimal fit; E: Relative densities of genotyped individuals plotted against the discriminant function 1 from DAPC, representing genetic divergence among genetic groups.

DAPC described that the evolutionary clustering differed across sampled locations with *K*=4, based on the lowest BIC score (Fig. 2D). Based on the K-means clustering (DAPC), the first discriminant function clearly separates breeding populations, Finland and Kazakhstan from the other two groups, whereas individuals sampled from stopover and wintering sites in India exhibit a mix of two distinct genetic clusters. Membership probabilities for Finland and Kazakhstan populations were close to 100% for many individuals with mixing with other sampled individuals in India ranging between 5% and 75%. Surprisingly, individuals sampled in North and South India sites showed weak mixing with two breeding populations (Fig. 2C and 2E). Three individuals sampled in South India showed more than 75% −100% proportion of ancestry from the breeding population suggesting these individuals might have originated from Finland and Kazakhstan. and individual sampled in wintering sites.

## Discussion

We used SNP markers to determine the degree of migratory connectivity between two breeding populations and corresponding non-breeding areas of the BRW. The BRW populations exhibited low but significant *F*_ST_ values, which could result from range expansion of large populations, although present-day gene flow might remain low. Contrary to our second expectation, the individual-based DAPC analysis detected genetic structure among breeding populations and wintering individuals. However, the structure observed could result from limited sampling.

Our data indicate that two breeding populations of the BRW, Kazakhstan and Finland, predominantly winter in other unsampled parts of India, although a few individuals may overwinter at our study sites. However, with the present data, it appears that inter-population mixing is poor due to high population spread or site fidelity. Ringing records from India showed the recapture of individuals in consecutive winters in the same urban patch in South India (FI *pers. obs.*). This also suggests that different individuals from one breeding population might spend winter at different sites, whereas specific individuals show site fidelity in wintering areas. Therefore, localised changes in wintering sites might affect subsets of a specific Palearctic breeding population and could be reflected in their survival and population trends. Migratory connectivity is also reflected in the sharing of parasites between these populations −a large proportion of *Haemoproteus* lineages belonging to the *H. belopolsyki* complex were shared only within breeding *Acrocephalus* warblers breeding in sympatry in European quarters (Ishtiaq 2017).

A limitation of our study is the lack of samples from breeding BRW populations in Russia or other parts of Central Asia and better sampling across the wintering ground. Our individual level assignments of migrant birds back to breeding populations further support this point. Given the large breeding distribution of the BRW, we found a very low proportion of individuals from Finnish and Kazakhstani breeding populations mixing in wintering areas, which implies that specific populations exhibit preference for wintering site and limited spatial mixing on breeding grounds. It is important to note that the Indian subcontinent as the main or entire wintering location is crucial for the long-term future of this species. Persistence and protection of suitable habitat in wintering locations are as important as in breeding grounds. While our study does not address a specific conservation concern, it can be used as a driver for better local conservation policies by highlighting the preservation of population-specific wintering habitat for migrant species. This may have important implications for understanding any population changes from either breeding or wintering areas. Our results provide a first insight into the migratory connectivity of the BRW. Further research on the use of understudied Indo-European flyway by this species is needed and can build on this study.

## Acknowledgements

We thank Wellcome Trust/DBT India Alliance Fellowship (IA/I(S)/12/2/500629) to FI for financial support for this research. Our sincere thanks to Uttarakhand and Karnataka Forest Department for providing permission to collect avian blood samples.

## Supplementary information S1

### GBS library preparation

Briefly, 100 ng of DNA was digested for 4h at 75°C with *Ape*KI (New England Biolabs, Ipswitch, MA) in 20 µL volumes containing 1× NEB Buffer 3 and 3.6 U *Ape*KI. Barcoded adapters were then ligated to sticky ends by adding 30 µL of a solution containing 1.66× ligase buffer with ATP and T4 ligase (New England Biolabs) to each well. Samples were incubated at 22°C for 1 h and heated to 65°C for 30 min to inactivate the T4 ligase. Sets of 24 digested DNA samples, each with a different barcode adapter, were combined (5 µL each) and purified using a commercial kit (QIAquick PCR Purification Kit; Qiagen, Valencia, CA) according to the manufacturer’s instructions. DNA samples were eluted in a final volume of 25 µL. Restriction fragments from each library were then amplified in 50 µL volumes containing 10 µL pooled DNA fragments, 25 ul of KAPA HiFi HotStart ReadyMix PCR Kit (Catalog: 0370, KAPA BIOSYSTEMS), and 1 ul of each of the P5 and P7 dual indexing primers (12.5 pmol). These primers contained complementary sequences for amplifying restriction fragments with ligated adapters, binding PCR products to oligonucleotides that coat the Illumina sequencing flow cell and priming subsequent DNA sequencing reactions. The final PCR products were purified with 0.9X AMPure XP beads (Catalog: A63881, Beckman Coulter) to remove unused primers.

Two different types of adapters were used in this protocol. The ‘‘barcode’’ adapter terminates with a 4 to 8 bp barcode on the 39 end of its top stand and a 3 bp overhang on the 59 end of its bottom strand that is complementary to the ‘‘sticky’’ end generated by ApeKI (CWG). The sequences of the two oligonucleotides comprising the barcode adapter are: 59-ACACTCTTTCCCTACACGACGCTCTTCCGATCTxxxx and 59 CWGyyyyAGATCGGAAGAGCGTCGTGTAGGGAAAGAGTGT and, where ‘‘xxxx’’ and ‘‘yyyy’’ denote the barcode and barcode complement and sequences, respectively. The second, or ‘‘common’’, adapter has only an ApeKI-compatible sticky end: 59-CWGAGATCGGAAGAGCGGTTCAGCAGGAATGCCGAG and 59-CTCGGCATTCCTGCTGAACCGCTCTTCCGATCT. Adapters were designed so that the ApeKI recognition site did not occur in any adapter sequence and was not regenerated after ligation to genomic DNA. Adapter design also allows for either single-end or paired-end sequencing on the Illumina, Inc. (San Diego, CA) NGS platforms.

**Fig. S1.**
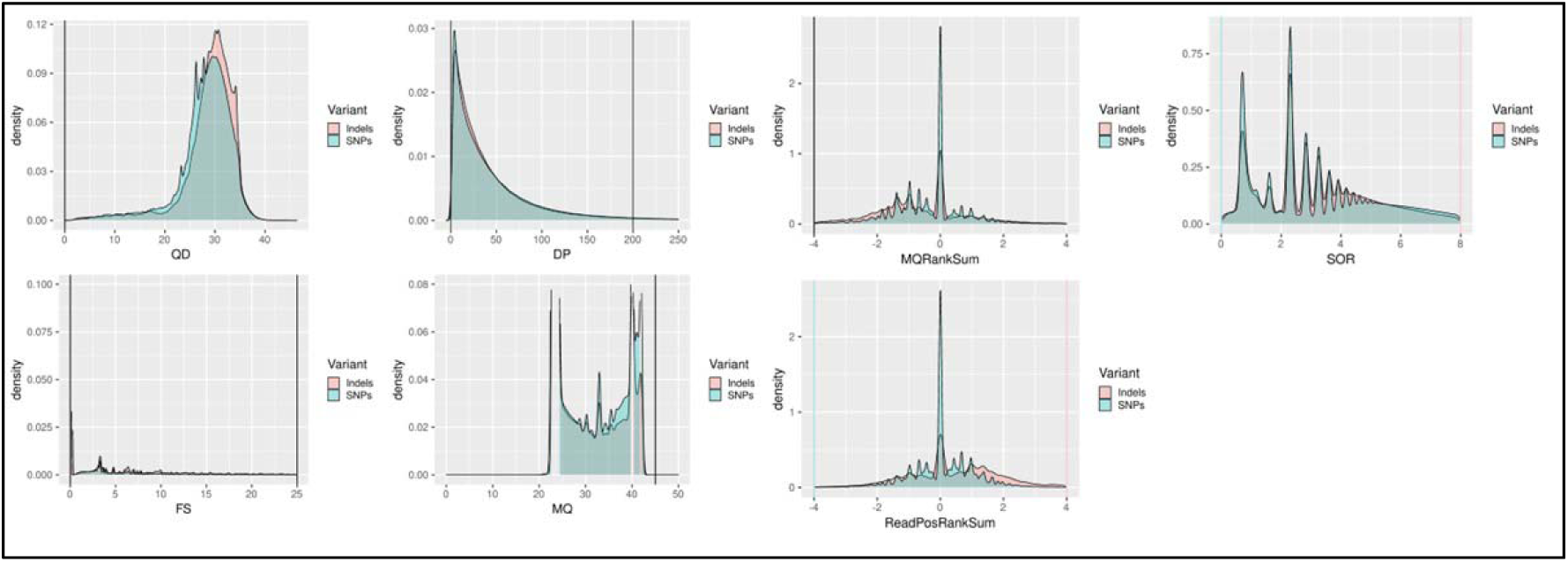
Diagnostic plots for variant scores to build distributions and define filtering cutoffs.

## References

Ali S and Ripley SD (1973) Handbook of the Birds of India and Pakistan, vol. 9, Oxford University Press, Bombay.

Altizer S, Bartel R, Han BA (2011) Animal migration and infectious disease risk. Science. 331:296–302.

Brlík, V., Ilieva, M., Lisovski, S. et al. (2018) First insights into the migration route and migratory connectivity of the Paddyfield Warbler using geolocator tagging and stable isotope analysis. J Ornithol 159, 879–882.

Chernetsov N and Markovets M (2022) The Indo-European Flyway of migrating songbirds: Crossing the arid plains of central Eurasia. Jour. Arid Env. 203: 104786.

Danecek P, Auton A, Abecasis G, Albers CA, Banks E, DePristo MA, Handsaker RE, Lunter G, Marth GT, Sherry ST, McVean G and Durbin R (2011) The variant call format and VCFtools. Bioinformatics, 27:2156–2158.

Dingle H and Drake VA (2007) What is Migration? BioScience 57: 113−121.

Dyrcz, A. (2020). Blyth’s Reed Warbler (Acrocephalus dumetorum), version 1.0. In Birds of the World (J. del Hoyo, A. Elliott, J. Sargatal, D. A. Christie, and E. de Juana, Editors). Cornell Lab of Ornithology, Ithaca, NY, USA. 10.2173/bow.blrwar1.01

Elshire RJ, Glaubitz JC, Sun Q, Poland JA, Kawamoto K, Buckler ES et al. (2011) A Robust, Simple Genotyping-by-Sequencing (GBS) Approach for High Diversity Species. PLoS ONE 6(5): e19379.

Ginn HB and Melville DS (1983). British Trust for Ornithology, 112pp.

Hahn, S., Amrhein, V., Zehtindijev, P. & Liechti, F. (2013) Strong migratory connectivity and seasonally shifting isotopic niches in geographically separated populations of a long-distance migrating songbird. Oecologia, 173, 1217–1225.

Finch T, Butler SJ, Franco AM, Cresswell W (2017) Low migratory connectivity is common in long-distance migrant birds. J Anim Ecol. 86:662−673.

Gruber B, Unmack PJ, Berry OF, Georges A. (2018) dartr: An r package to facilitate analysis of SNP data generated from reduced representation genome sequencing. Mol Ecol Resour. 18(3):691–699.

Ishtiaq F (2017) Exploring host and geographical shifts in transmission of haemosporidians in a Palaearctic passerine wintering in India. J Ornithol.158(3):869–874.

Jetz W, Thomas GH, Joy JB, Hartmann K, Mooers AO (2012) The global diversity of birds in space and time. Nature. 491:444–8.

Jenkins TL, Ellis CD & Stevens JR (2019) SNP discovery in European lobster (*Homarus gammarus)* using RAD sequencing. Conservation Genet Resour 11: 253–257.

Jombart T (2008) *adegenet*: a R package for the multivariate analysis of genetic markers, Bioinformatics, 24:1403–1405.

Kamvar ZN, Tabima JF, Grünwald NJ. (2014) Poppr: an R package for genetic analysis of populations with clonal, partially clonal, and/or sexual reproduction. PeerJ 2:e281 doi:10.7717/peerj.281

Koleček, J., Procházka, P., El-Arabany, N., Tarka, M., Ilieva, M., Hahn, S., Honza, M., de la Puente, J., Bermejo, A., Gürsoy, A., Bensch, S., Zehtindjiev, P., Hasselquist, D. and Hansson, B. (2016), Cross-continental migratory connectivity and spatiotemporal migratory patterns in the great reed warbler. J Avian Biol, 47: 756–767.

Jombart T, Ahmed I. (2011) Adegenet 1.3-1: new tools for the analysis of genome-wide SNP data. Bioinformatics 27:3070–3071.

Kenny EM, Cormican P, Gilks WP, Gates AS, O’Dushlaine CT et al. (2011). Multiplex target enrichment using DNA indexing for ultra-high throughput SNP detection. DNA Res. 18:31–38.

Kraus RH, van Hooft P, Megens HJ, Tsvey A, Fokin SY, Ydenberg RC, Prins HH (2013) Global lack of flyway structure in a cosmopolitan bird revealed by a genome wide survey of single nucleotide polymorphisms. Mol Ecol. 22: 41−55.

Lemke, H.W., Tarka, M., Klaassen, R.H.G., _Akesson, M., Bensch, S., Hasselquist, D. & Hansson, B. (2013) Annual cycle and migration strategies of a trans-Saharan migratory songbird: a geolocator study in the great reed warbler. PLoS ONE, 8, e79209.

Lislevand, T., Chutný, B., Byrkjedal, I., Pavel, V., Briedis, M., Adamik, P., & Hahn, S. (2015) bird study red-spotted bluethroats Luscinia s. svecica migrate along the Indo-European flyway: A geolocator study. Bird Study, 62, 508–515.

Lisovski, S., Neumann, R., Albrecht, T., Munclinger, P., Ahola, M.P., Bauer, S., Cepak, J., Fransson, T., Jakobsson, S., Jaakkonen, T., Klvana, P., Kullberg, C., Laaksonen, T., Metzger, B., Piha, M., Shurulinkov, P., Stach, R., Ström, K., Velmala, W., Briedis, M., 2021. The Indo-European flyway: opportunities and constraints reflected by common rosefinches breeding across Europe. J. Biogeogr. 48 (6), 1255–1266.

McKenna A, Hanna M, Banks E, Sivachenko A, Cibulskis K, Kernytsky A, Garimella K, Altshuler D, Gabriel S, Daly M and DePristo MA (2010). The genome analysis toolkit: A MapReduce framework for analyzing next-generation DNA sequencing data. Genome Research, 20:1297–1303.

Peterson BK, Weber JN, Kay EH, Fisher HS, Hoekstra HE (2012). Double digest RADseq: an inexpensive method for de novo SNP discovery and genotyping in model and non-model species. PLoS One 7, e37135.

Procházka, P., Brlík, V., Yohannes, E., Meister, B., Auerswald, J., Ilieva, M. and Hahn, S. (2018), Across a migratory divide: divergent migration directions and non-breeding grounds of Eurasian reed warblers revealed by geolocators and stable isotopes. J Avian Biol, 49: jav-012516.

Reifová R, Majerová V, Reif J, Ahola M, Lindholm A and Procházka P. (2016). Patterns of gene flow and selection across multiple species of Acrocephalus warblers: footprints of parallel selection on the Z chromosome. BMC Evolutionary Biology 16(1):130.

SoIB 2020. State of India’s Birds: Range, trends and conservation status. The SoIB Partnership. Pp 50.

Stach, R., Kullberg, C., Jakobsson, S., Ström, K., & Fransson, T. (2016). Migration routes and timing in a bird wintering in South Asia, the Common Rosefinch Carpodacus erythrinus. Journal of Ornithology, 157, 671–679.

Stutchbury BJM, Tarof SA, Done T, Gow E, Kramer PM, Tautin J, Fox JW, Afanasyev V (2009) Tracking long-distance songbird migration by using geolocators. Science 323: 896

Van der Auwera GA, Carneiro MO, Hartl C, Poplin R, del Angel G, Levy-Moonshine A, Jordan T, Shakir K, Roazen D, Thibault J, Banks E, Garimella KV, Altshuler D, Gabriel S, DePristo MA (2013) From fastQ data to high-confidence variant calls: the genome analysis toolkit best practices pipeline. Curr Protoc Bioinform 43(1):11.10.1-11.10.33

Webster MS, Marra PP, Haig SM, Bensch S, and Holmes RT (2002) Links between worlds: unraveling migratory connectivity. Trends in Ecology and Evolution. 17:76–83.

Yan J, Vétek G, Pal C et al. (2021) ddRAD sequencing: an emerging technology added to the biosecurity toolbox for tracing the origin of brown marmorated stink bug, *Halyomorpha halys* (Hemiptera: Pentatomidae). BMC Genomics 22: 355.

Zhao T, Ilieva M, Larson K et al. (2020) Autumn migration direction of juvenile willow warblers (*Phylloscopus t. trochilus* and *P. t. acredula*) and their hybrids assessed by qPCR SNP genotyping. Mov Ecol 8, 22.

